# Force-Responsive Synthetic Cells for Localized Fibrinolysis

**DOI:** 10.64898/2026.12.23.776483

**Authors:** Cheng-Yen Lin, Sapun H. Parekh, Allen P. Liu

## Abstract

Thrombolytic therapy using tissue plasminogen activator (tPA) remains the clinical gold standard for treating acute ischemic stroke and deep vein thrombosis. However, systemic administration carries significant off-target bleeding risks and struggles to resolve mature, highly contracted fibrin blood clots. Here, we present a mechano-responsive synthetic cell platform equipped with mechanosensitive channels that directly transduce compressive strain into localized plasminogen-mediated liquefaction of fibrin. We reconstituted mechanosensitive channel of large conductance (MscL) into giant unilamellar vesicles (GUVs) that co-encapsulate calcium-dependent phospholipase A_2_ (PLA_2_) and tPA as a thrombolytic payload. Under mechanical stress, MscL opening mediates a calcium influx that activates PLA_2_, driving rapid vesicle rupture and payload release. When embedded within a 3D fibrin matrix and subjected to compressive loading, force-triggered rupture synthetic cells and release tPA, converting plasminogen to plasmin and degrading the surrounding matrix. The fibrin gel storage modulus decreases from ∼ 100 Pa to < 0.01 Pa, whereas no modulus change is observed when synthetic cells do not contain MscL or are uncompressed. This platform offers a synthetic cell-based strategy for clot dissolution based on local mechanical microenvironmental cues.

## 1. Introduction

Thrombotic disorders, including acute ischemic stroke, myocardial infarction, and deep vein thrombosis, represent leading causes of mortality and long-term disability worldwide [1,2]. The current gold standard for acute clinical management relies on intravenous administration of recombinant tissue plasminogen activator (tPA) to initiate enzymatic fibrinolysis [3]. However, systemic tPA administration suffers from severe clinical limitations, notably a narrow therapeutic time window (≤ 4.5 h) and a substantial risk of life-threatening hemorrhagic transformation [4]. Furthermore, mature arterial and venous thrombi undergo intensive platelet-driven clot contraction, wherein activated platelets generate substantial internal traction forces (29 nN from each platelet) that compact the fibrin scaffold and densely pack erythrocytes into polyhedrocytes [5–8]. This mechanical contraction significantly reduces clot permeability, creates a physical barrier, and hinders the passive diffusion and penetration of systemic thrombolytic agents into the clot core [9]. To overcome these physical and biochemical barriers, precision drug delivery systems capable of sensing local microenvironmental cues—such as shear stress, osmotic gradients, or compressive forces—have drawn significant interest [10,11].

In recent years, bottom-up synthetic biology has enabled the design of synthetic cells based on giant unilamellar vesicles (GUVs) that emulate complex biological behaviors, including cell-free protein expression, metabolic cascade signaling, and stimuli-responsive cargo release [12–14]. Reconstituting mechanosensitive protein channels into synthetic lipid membranes offers a powerful strategy for transforming passive lipid vesicles into autonomous, mechanical-strain-sensing micro-reactors [15–18]. Among mechanosensitive channels, the mechanosensitive channel of large conductance (MscL) from *Escherichia coli* serves as an ideal molecular transducer. MscL opens a non-selective pore (∼3 nm in diameter) in response to elevated membrane tension (10-12 mN/m), allowing rapid passive diffusion of ions and small molecules across lipid bilayers [19,20]. When combined with cell-free expression (CFE) systems, MscL can be synthesized in situ directly within GUVs, ensuring functional insertion into synthetic lipid bilayers [15,21].

Here, we present a mechano-responsive synthetic cell system that directly links mechanical compression to the release of an enzymatic payload and subsequent matrix dissolution. By co-encapsulating a CFE system with MscL DNA, calcium-dependent phospholipase A2 (PLA_2_), and thrombolytic payloads within lipid vesicles, we construct synthetic cells that lyse and release their payloads when a force is applied to induce membrane deformation and increase membrane tension. External mechanical pressure or osmotic pressure activates MscL, allowing calcium (Ca^2+^) influx into the vesicles. Internal Ca^2+^ rapidly activates PLA_2_, which hydrolyzes the sn-2 ester bond of membrane phospholipids, driving rapid vesicle leakage and rupture [22,23]. As a demonstration, we embedded mechano-responsive vesicles within a 3D fibrin matrix containing plasminogen. Under mechanical compression, MscL on the incorporated vesicles opens, allowing extracellular calcium ions to enter and activate internal PLA_2_. As PLA_2_ hydrolyzes the lipid membrane, encapsulated tPA is released to convert plasminogen into active plasmin [3,24], which cleaves the fibrin network and transitions the solid viscoelastic fibrin gel (*G’* ≈ 100 Pa) into a liquefied fluid (*G’* < 0.01 Pa) [25,26]. This mechanosensitive synthetic cell platform thus offers a new strategy for localized clot dissolution driven by the contraction forces within a blood clot. To the best of our knowledge, this is the first report that uses a 3D fibrin gel to demonstrate mechanosensing-actuated payload release and on-demand matrix degradation. Beyond targeted thrombolysis, compartmentalizing force-sensing machinery within dispersed vesicles – rather than chemically modifying the hydrogel polymer backbone – establishes a modular, generalizable strategy for engineering physical-stimuli-responsive biomaterials for diverse biomedical applications.

## 2. Methods

### 2.1 Materials and reagents

1-palmitoyl-2-oleoyl-sn-glycero-3-phosphocholine (16:0-18:1 PC, POPC), 1,2-dioleoyl-sn-glycero-3-phosphoethanolamine-N-(lissamine rhodamine B sulfonyl (18:1 Liss Rhod PE) and 1,2-dipalmitoyl-sn-glycero-3-phosphoethanolamine-N-(7-nitro-2-1,3-benzoxadiazol-4-yl) (NBD-PE) were purchased from Avanti Polar Lipids (Alabaster, AL). RNase Inhibitor, Murine (M0314S), Q5® High-Fidelity DNA Polymerase (M0491S), and Deoxynucleotide (dNTP) Solution Mix (N0447S) were purchased from New England Biolabs. Plasmin from bovine plasma was purchased from Innovative Research. Thermo Scientific™ Nunc 96-well optical-bottom plate (#165305) were purchased from Thermo Fisher Scientific Co. (Waltham, MA, USA). Phospholipase A2 from honey bee venom (P9279), thrombin from bovine plasma (T4648), fibrinogen from bovine plasma (341573), tissue plasminogen activator (612200), plasminogen (528175), Corning® Elplasia® 384 well microplate (#4447), Corning® 384 well low volume microplate (#CLS3540), cholesterol, light mineral oil (Cat# M5904), OptiPrep™ density gradient medium, calcium chloride, EGTA, calcium ionophore A23187 and all other chemicals were purchased from Millipore-Sigma (St. Louis, MO, USA) unless otherwise specified. The calcium indicator R-GECO was purified by a lab member using standard protein purification methods.

### 2.2 Preparation of GUVs

GUVs were prepared using the inverted emulsion method [27]. A lipid mixture containing POPC (89.9 mol%), cholesterol (10 mol%), and rhodamine-PE (0.1 mol%) was dissolved in chloroform. For the ionophore experiment, rhodamine-PE was replaced with the same molar percentage of NBD-PE. The chloroform was removed under a gentle argon flow, followed by vacuum desiccation for 30 minutes. The dried lipids were then resuspended in mineral oil to yield a final lipid concentration of 0.5 mM. The lipid-in-oil mixture was sonicated for 15 minutes and heated at 60 °C for 45 minutes to ensure complete dissolution. Next, an oil-water interface was established by layering 300 μL of the lipid-in-oil mixture over 300 μL of outer aqueous buffer (0.2 M Tris and 0.68 M HEPES, pH 7.4, which provides a broader buffering range with two buffer components). The outer aqueous buffer was diluted to match the osmolarity of the inner solution. The mixture was then incubated at room temperature for 30-60 minutes. The inner solution was prepared in a 1.5 mL tube. For cell-free-expressing GUVs, 20 μL of the inner solution contained 13 μL of PUREfrex®2.0, supplemented with 15 nM MscL-sfGFP linear DNA (**Table S1**), 5% Opti-Prep, 1000 units/mL murine RNase inhibitor, 2 μM Cy5 dye, 0.5 mM EGTA, 10 μM PLA_2_, and 2 μg/mL tPA. Afterward, 20 μL of the inner solution was added to 600 μL of the lipid-in-oil mixture and pipetted vigorously to generate a water-in-oil emulsion. Finally, the emulsion was added on top of the oil–water interface mixture, which was made by placing lipid oil on and centrifuged at 6,000 × *g* for 10 minutes at room temperature to drive the monolayer droplets down to form bilayer vesicles. After centrifugation, the oil was carefully removed. The pelleted vesicles were gently resuspended and collected in a clean tube.

### 2.3 CFE assays

The CFE reaction was carried out using PUREfrex® 2.0 (GeneFrontier) according to the manufacturer’s instructions. Each 20 μL reaction contained either a plasmid or linear DNA template (final concentration of 15 nM) and murine RNase inhibitor (1000 units/mL). The bulk reactions were performed in 1.5 mL Eppendorf tubes and incubated at 37 °C for 12 hours. For MscL-sfGFP expression in GUVs, the CFE reaction was encapsulated inside GUVs during inverted emulsion assembly. Bulk reaction kinetics were monitored via sfGFP fluorescence (λ_ex_ = 485 nm, λ_em_ = 528 nm) using a BioTek Synergy H1 microplate reader.

### 2.4 DNA preparation

Linear DNA of MscL-sfGFP was reconstituted and amplified from the construct used in a previous study [28]. Amplified DNA was purified using QIAGEN QIAquick PCR Purification Kit (28104).

### 2.5 PLA_2_ membrane hydrolysis

For external PLA_2_ cleavage, GUVs encapsulating Cy5 dye were incubated in the outer buffer (0.2 M Tris and 0.68 M HEPES, pH 7.4) containing 10 μM PLA_2_ and 4 mM CaCl_2_. For functional validation of calcium ionophore A23187, GUVs encapsulating 30 μM R-GECO and 0.5 mM EGTA were prepared with 4 mM CaCl_2_ either inside or outside the vesicles. EGTA was used to create a zero-calcium environment. Then, 2 μM A23187 was added to the bulk outer solution to observe the fluorescence change of R-GECO. For assays with internally loaded PLA_2_, GUVs encapsulating 10 μM PLA_2_ and 0.5 mM EGTA were incubated in an outer solution containing 2 μM A23187 and 4 mM CaCl_2_.

### 2.6 MscL activation by hypo-osmotic shock

For GUVs encapsulating the CFE reaction for MscL expression, 0.5 mM EGTA, 10 μM PLA_2_, and 2 μg/mL tPA were co-encapsulated. After 12 hours of incubation at 37 °C, a 100 mOsm hypo-osmotic shock was induced by adding water to the bulk solution. After several minutes, R-GECO fluorescence and subsequent rupture of GUVs were observed under a confocal microscope. GUV survival rates (*N*_*post*_/*N*_*pre*_) were evaluated by counting intact GUVs across three independent microscopic fields of view before and 30 minutes post-treatment.

### 2.7 Fibrin gel formation and degradation

Fibrin gels were formed by mixing fibrinogen and thrombin. Polymerization was initiated by adding thrombin to 96-well plates containing fibrinogen, followed by incubation at room temperature for 15 minutes. For optical density measurement of different concentrations of fibrinogen and thrombin, fibrin gels were formed by mixing fibrinogen, thrombin, and GUV outer buffer. For experiments in which GUVs were embedded inside fibrin gels, fibrin gels were formed using 5 mg/mL fibrinogen, 5 U/μL thrombin, GUVs outer buffer (0.2 M Tris and 0.68 M HEPES) and 200 μg/mL plasminogen. The dissolution process of fibrin gels was monitored through changes in turbidity; measuring the optical density at 540 nm (OD_540_) indicates the extent of gel dissolution. As a positive control for fibrin gel dissolution, 10 μg/mL tPA was added on top of the gel.

### 2.8 Mechanical compression and degradation kinetics of fibrin gel

After fibrin gels formed in a 96-well plate, mechanical compression was applied by using a planar weight of 5.05 g to exert a static compressive load over an area of 32 mm^2^. Gel degradation kinetics (ΔOD_540_) was recorded with a plate reader over 12 hours at 37 °C.

### 2.9 Confocal microscopy and image analysis

Fluorescence imaging was conducted on an inverted microscope (IX-81, Olympus) outfitted with a spinning-disk confocal scanner (CSU-X1, Yokogawa), a 60×/1.4 NA oil-immersion Plan-Apochromat objective (Olympus), and a laser system (Solamere Technology) controlled via National Instruments DAQ-MX. Images were recorded with an iXON3 EMCCD camera (Andor Technology) operated through MetaMorph software (Molecular Devices). Fluorescence images of NBD-PE and MscL-sfGFP were obtained using 488-nm excitation. R-GECO and Rhod-PE were imaged using 561-nm excitation, and Cy5 dye was imaged using 640-nm excitation. All images were analyzed using custom Python code developed with assistance from Gemini (Gemini 3.1), with manual checks and adjustments, followed by cross-checking and analysis in ImageJ.

### 2.10 Oscillatory shear rheology analysis

Rheological measurements were performed 12 hours post-compression using a Discovery HR-20 (TA Instruments) rheometer with a 20 mm stainless steel parallel-plate geometry, a Peltier plate maintained at 37 °C. Samples were loaded with a 1.1 mm measuring gap and a 50 μm trim gap offset. Oscillatory frequency sweeps were conducted at a constant strain amplitude of 1.0% across an angular frequency range of 62.83 to 0.628 rad/s (10 to 0.1 Hz), recording 5 logarithmically spaced points per decade. Storage modulus (*G’*) and loss modulus (*G’’*) were measured.

## 3. Results

### 3.1 Calcium-dependent PLA_2_ hydrolysis drives leakage and rupture of lipid bilayer

To establish a controlled-release module, we investigated the catalytic activity of PLA_2_ on lipid membrane integrity. PLA_2_ specifically hydrolyzes the sn-2 ester bond of glycerophospholipids, generating free fatty acids and lysophospholipids. The accumulation of lysophospholipids alters membrane curvature and creates packing defects that lead to pore formation and vesicle rupture.

We first evaluated PLA_2_ activity by adding it externally to GUVs encapsulating Cy5 dye (**Fig. 1a**). As a control, GUVs were exposed to 4 mM Ca^2+^ without PLA_2_ and remained intact for over 30 minutes with no dye leakage. In contrast, the presence of 10 μM PLA_2_ and 4 mM Ca^2+^ in the bulk solution induced rapid membrane hydrolysis, causing dye leakage and complete GUV rupture within 3 minutes.

**Figure 1.**
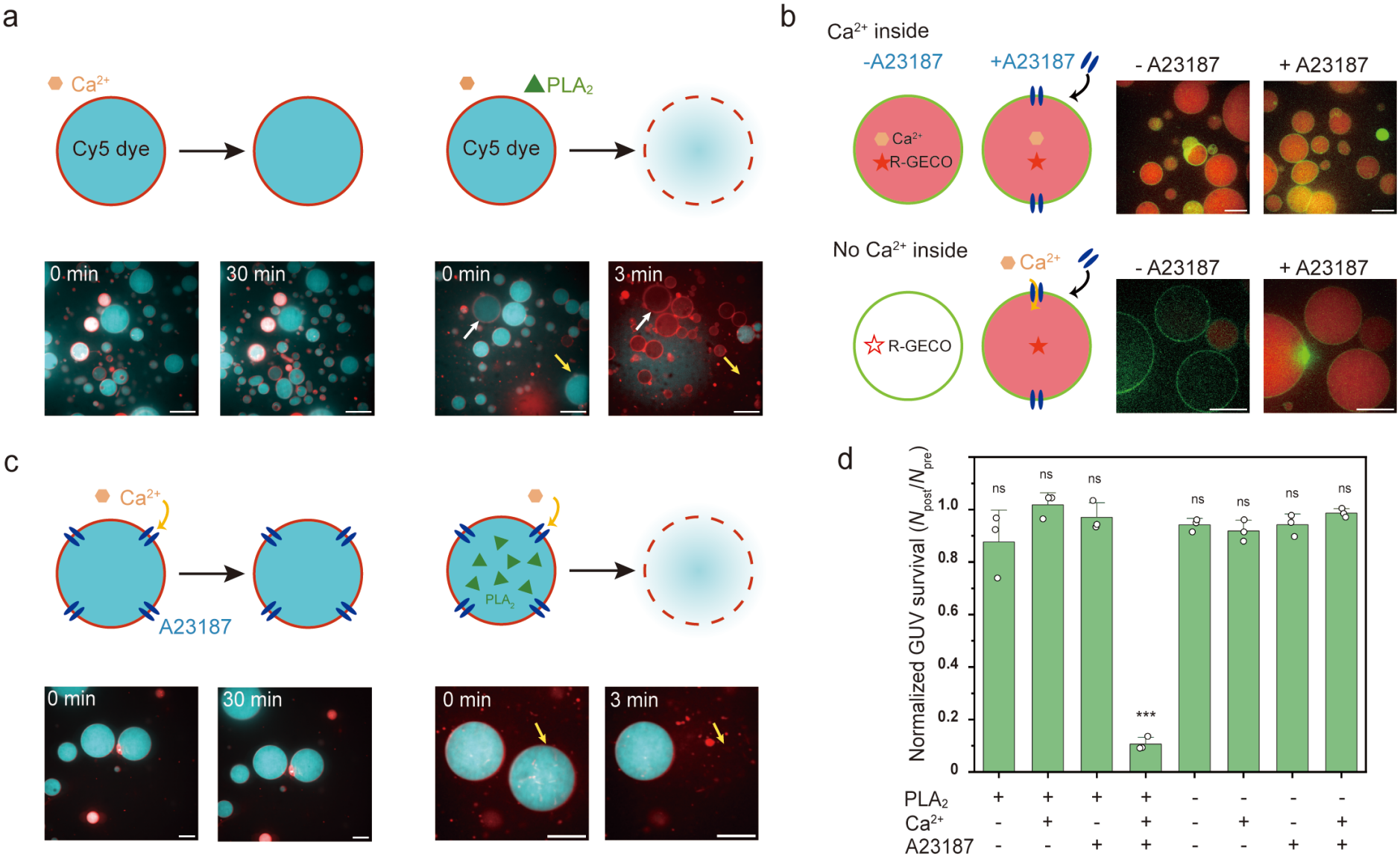
PLA_2_ activity induces lipid membrane hydrolysis and GUV rupture. (a) External PLA_2_ activity on GUVs. Left: Control GUVs encapsulating Cy5 dye exposed to Ca^2+^ alone remain intact. Right: GUVs encapsulating Cy5 dye exposed to PLA_2_ and Ca^2+^ in bulk solution. Upon PLA_2_ activation, phospholipid hydrolysis triggers GUV leakage (white arrow) and rupture (yellow arrow) within 3 minutes. (b) Functional validation of calcium ionophore A23187 using the red calcium reporter R-GECO. Top: Positive control with internal Ca^2+^ exhibiting red fluorescence with and without calcium ionophore A23187. GUV membrane was labeled with NBD-PE (green). Bottom: GUVs lacking internal Ca^2+^ show red fluorescence only after external addition of A23187 and Ca^2+^. (c) Encapsulated (internal) PLA_2_ activity in GUVs. Left: Control GUVs without encapsulated PLA_2_ remain intact 30 minutes after A23187 and Ca^2+^ addition. Right: GUVs encapsulating PLA_2_ rapidly rupture within 3 minutes following Ca^2+^ influx (yellow arrow tracks a GUV before and after rupture). (d) Quantification of GUV survival rate by using software tool, defined as *N*_post_ / *N*_pre_ (number of intact GUVs 30 minutes post-treatment divided by pre-treatment count in 3 randomly selected fields of view), under different experimental conditions. Statistical significance was determined by three-way ANOVA and Tukey-Kramer test (ns = not significant, *** *p* < 0.001). n = 3 independent experiments with 88 to 332 GUVs with a size range of 5-20 μm in the pre-treatment count. Concentrations: PLA_2_ = 10 μM. R-GECO = 30 μM. A23187 = 2 μM. Ca^2+^ = 4 mM. Cy5 = 2 µM. Scale bars: 20 μm.

To establish PLA_2_ activity internally, we validated calcium ionophore A23187 using the calcium reporter R-GECO (30 μM) inside GUVs labeled with NBD-PE membrane dye (**Fig. 1b**). GUVs encapsulating internal Ca^2+^ displayed strong red fluorescence with or without the ionophore. Conversely, GUVs prepared with a calcium-free internal buffer (0.5 mM EGTA) showed no red fluorescence in the presence of external Ca^2+^; adding 2 μM A23187 triggered immediate Ca^2+^ influx and activation of R-GECO fluorescence, confirming functional ionophore insertion.

Next, we evaluated internal PLA_2_-mediated GUV rupture (**Fig. 1c**). GUVs encapsulating Cy5 dye remained stable for at least 30 minutes after A23187 treatment in a 4 mM Ca^2+^ environment in the absence of encapsulated PLA_2_. However, GUVs encapsulating PLA_2_ underwent rapid rupture and Cy5 release within 3 minutes of A23187 addition to the bulk solution due to Ca^2+^ influx and subsequent PLA_2_ activation within the GUVs. Quantification of GUV survival rate (*N*_*post*_ / *N*_*pre*_, defined as the ratio of intact GUVs 30 minutes post-treatment to initial counts across three random fields of view) confirmed that significant vesicle loss occurred exclusively when internal PLA_2_, external Ca^2+^, and A23187 ionophores were all present (0.11 ± 0.02, *p* < 0.001, whereas all the control groups maintained survival rates above 0.85) (**Fig. 1d**).

### 3.2 Cell-free synthesis of MscL enables PLA_2_ activation and vesicle rupture

Having validated internal PLA_2_ as a rupture actuator, we incorporated MscL as a mechanosensitive gate.

MscL fused to superfolder GFP (MscL-sfGFP) was first expressed in bulk using PURE (<u>P</u>rotein synthesis <u>U</u>sing <u>R</u>ecombinant <u>E</u>lement) CFE system (**Fig. 2a**). Real-time expression kinetics for 12 hours at 37 °C demonstrated sfGFP fluorescence accumulation plateauing after 6-8 hours, whereas the DNA-free negative control displayed no background signal (**Fig. 2b**).

**Figure 2.**
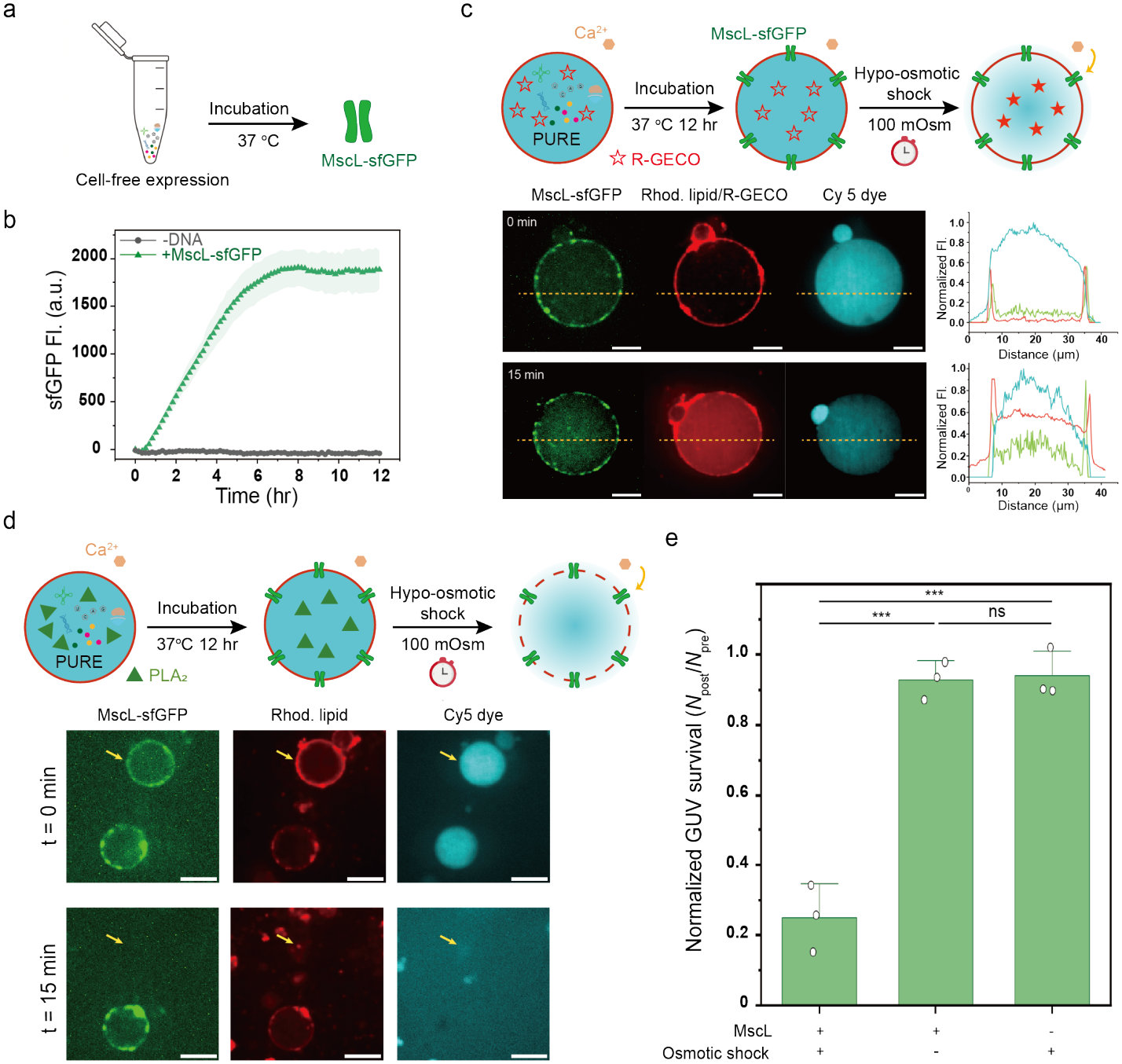
CFE Mechanosensitive channel MscL inside GUVs enables calcium-dependent PLA_2_ activation and vesicle rupture. (a) Schematic representation of MscL-sfGFP expression via the PURE CFE system. (b) Real-time bulk synthesis kinetics of MscL-sfGFP over 12 h monitored by sfGFP fluorescence intensity, comparing the reaction containing plasmid DNA (+MscL-sfGFP) against a negative control without DNA (−DNA). Shaded bands represent standard deviation. n = 3-5. (c) Schematics of MscL-sfGFP expression by CFE in GUVs and Ca^2+^ influx triggered by hypo-osmotic shock (top). Representative confocal fluorescence images of MscL-sfGFP, Rhod. lipid/R-GECO, and Cy5 dye before and after 15 minutes of hypo-osmotic shock. Right plots show the corresponding fluorescence intensity profiles measured along the yellow dashed lines (green = MscL-sfGFP, red = Rhod. lipid/R-GECO, cyan = Cy5 dye). (d) Osmotic activation of encapsulated PLA_2_ via expressed MscL. Ca^2+^ influx through open MscL channels activates internal PLA_2_, leading to lipid membrane hydrolysis and GUV rupture. Yellow arrow tracks in representative fluorescence images show an individual GUV before and after rupture. (e) Quantification of GUV survival rate using a software tool, defined as *N*_post_ / *N*_pre_ (number of intact GUVs 30 minutes post-treatment divided by pre-treatment count). Statistical significance was determined by two-way ANOVA and Tukey-Kramer test (ns = not significant, *** p < 0.001). n = 3 independent experiments with 31 to 247 GUVs with a size range of 5-20 μm in the pre-treatment count. Concentrations: PLA_2_ = 10 μM. R-GECO = 30 μM. Ca^2+^ = 4 mM. Cy5 = 2 µM. Scale bar: 10 μm.

To confirm membrane integration and channel function, GUVs co-encapsulating the CFE system with MscL-sfGFP DNA, R-GECO, and Cy5 dye were incubated at 37 °C for 12 hours and then subjected to a 100 mOsm hypo-osmotic shock in the presence of 4 mM external Ca^2+^ (**Fig. 2c**). Confocal fluorescence microscopy and cross-sectional intensity profiling revealed localized green fluorescence rings along the membrane prior to shock (*t* = 0 min). After applying hypo-osmotic shock (*t* = 15 min), the internal R-GECO turned red, confirming Ca^2+^ influx through the opened MscL channels, and the Cy5 dye leaked out.

We next coupled cell-free expressed MscL with the internal PLA_2_ module to create an integrated mechanochemical rupture system. GUVs co-encapsulating PURE CFE, MscL DNA, PLA_2_, and Cy5 dye were incubated at 37 °C for 12 hours, then subjected to a 100 mOsm hypo-osmotic shock in the presence of 4 mM external Ca^2+^ (**Fig. 2d**). MscL opening mediated Ca^2+^ influx, activating PLA_2_ and causing GUV leakage and rupture within 15 minutes. Quantitative survival analysis showed a significant drop in survival rate for osmotically shocked MscL-expressing vesicles (0.25 ± 0.08, *p* < 0.001) compared to unshocked controls (0.93 ± 0.04) and MscL-free vesicles under osmotic shock (0.94 ± 0.06) (**Fig. 2e**). Altogether, these experiments demonstrate the integration of a mechanosensing input module and a rupture output module in GUVs, which we subsequently refer to as synthetic cells.

### 3.3 Fibrin gel formation, enzymatic degradation, and embedded GUV stability

To test synthetic cells in a tissue-mimicking matrix, we first added tPA directly on top of a fibrin gel, aiming to demonstrate that tPA can dissolve fibrin gel containing plasminogen. 3D fibrin gels were formed via thrombin-catalyzed polymerization of fibrinogen with plasminogen incorporating in the gel matrix (**Fig. 3a**).

**Figure 3.**
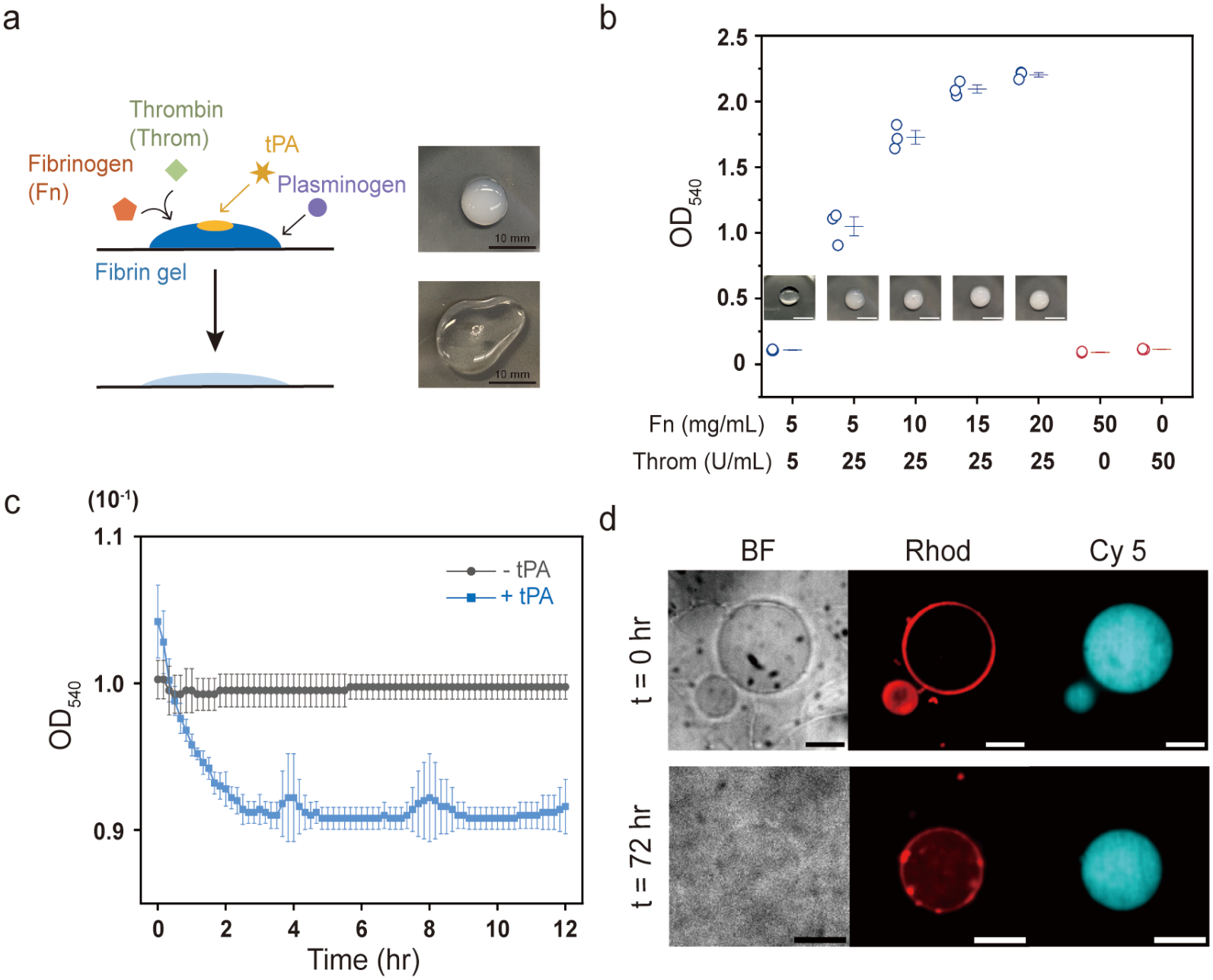
Fibrin gel formation, enzymatic degradation, and long-term GUV stability in the gel. (a) Left: Schematic depicting thrombin and fibrinogen polymerization into fibrin gel and tPA-mediated cleavage of plasminogen to plasmin for fibrin gel dissolution. Right: Images of intact (top) and dissolved (bottom) fibrin gels. Scale bar: 10 mm. (b) The optical density of fibrin gels (OD_540_) was measured across different concentrations of fibrinogen (Fn) and thrombin (Throm). Insets display macroscopic fibrin gel opacity. Scale bar: 10 mm. (c) Fibrin gel degradation kinetics monitored via OD_540_ over 12 hours in the presence (blue) or absence (grey) of tPA. (d) Long-term stability of GUVs encapsulating Cy5 dye embedded in 5 mg/mL fibrin gel was observed over 72 hr. Scale bar: 10 μm. Concentrations: tPA = 2 µg/mL. Plasminogen = 200 µg/mL. Cy5 = 2 µM.

We systematically titrated fibrinogen (5–50 mg/mL) and thrombin (0–50 U/mL) concentrations to optimize optical transparency and mechanical stability (**Fig. 3b**). Gel turbidity (OD @ 540 nm) increased with higher fibrinogen and thrombin concentrations. High fibrinogen concentrations (≥ 10 mg/mL) caused excessive mechanical confinement during polymerization, leading to vesicle deformation and leakage, with some even rupturing (**Fig. S1**). A formulation of 5 mg/mL fibrinogen and 5 U/mL thrombin yielded uniform fibrin gels that preserved vesicle integrity. Adding external tPA to 5 mg/mL fibrin gels resulted in rapid degradation, with OD_540_ dropping from 0.105 to 0.09 within 2 hours (**Fig. 3c**). We also added activated plasminogen (plasmin) externally to fibrin gels lacking plasminogen, which also led to rapid breakdown of the gels (**Fig. S2**). Confocal imaging confirmed that synthetic cells embedded in 5 mg/mL fibrin gels remained stable and spherical over 72 hours under static conditions (**Fig. 3d, S3**).

### 3.4 Compression-triggered synthetic cell rupture drives fibrin gel softening and liquefaction

Finally, we evaluated whether mechanical compression could trigger MscL opening, internal PLA_2_ activation, GUV rupture, and matrix dissolution (**Fig. 4a**). GUVs were embedded inside 3D fibrin gels formed via thrombin-catalyzed polymerization of fibrinogen. tPA was encapsulated inside GUVs, while plasminogen was incorporated into the surrounding fibrin gel matrix. Since MscL is activated by increased membrane tension, we hypothesized that compression would distort and stretch the membrane. Synthetic cells encapsulating MscL CFE machinery, PLA_2_, and tPA were embedded in 5 mg/mL fibrin gels. A static compressive stress of 1.55 kPa was applied for 1 minute using a custom 3D-printed support and weight (**Fig. 4a**). Different compressive loads were tested. Loads higher than 1.55 kPa caused unwanted rupture of the synthetic cells; thus, a compressive load of 1.55 kPa was selected.

**Figure 4.**
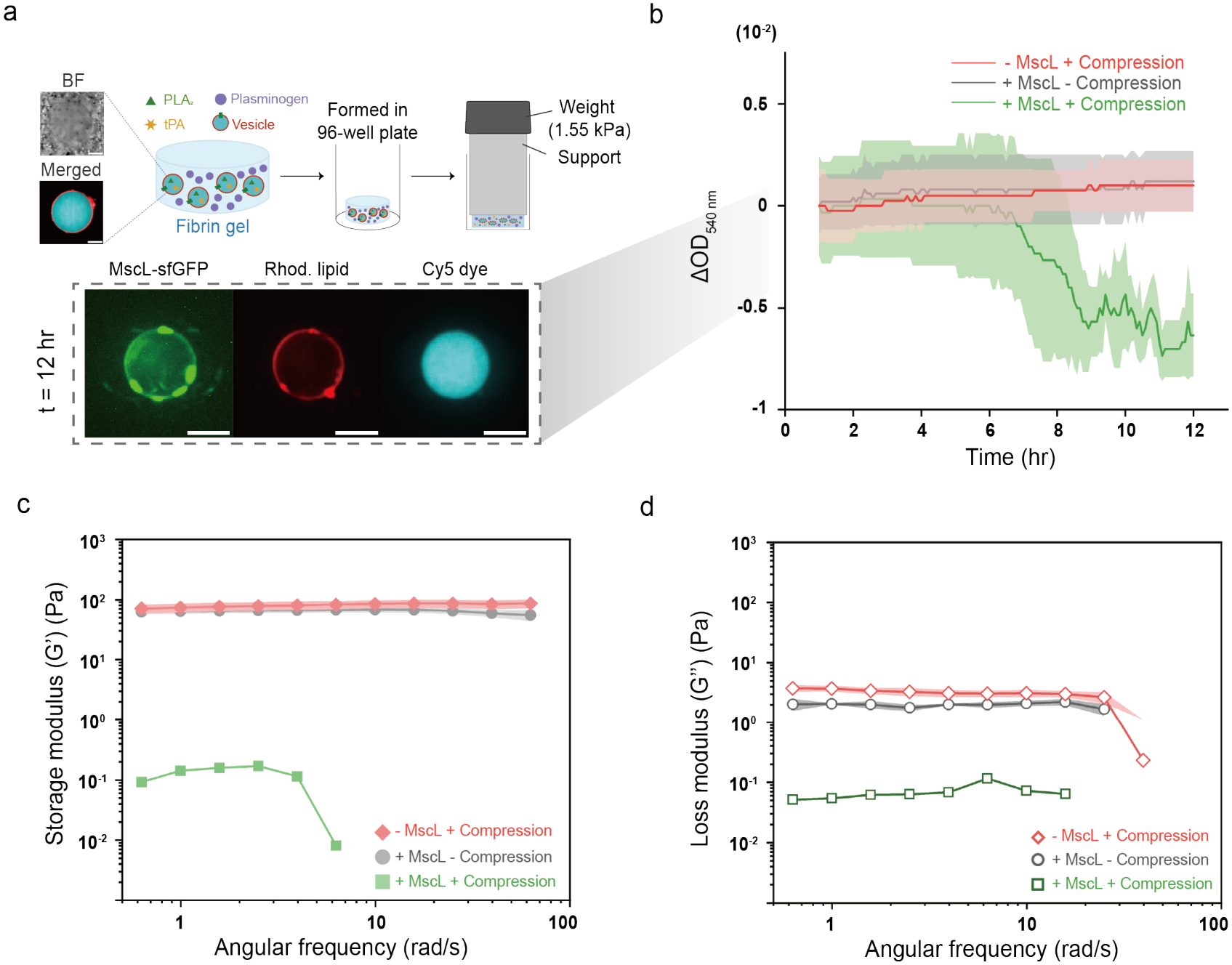
Rupture of mechanically triggered synthetic cells induces fibrin gel degradation and rheological softening. (a) Top: Schematic of GUV encapsulation in fibrin gels in a 96-well plate and the compression setup with a static load of 1.55 kPa on top of a support. Inset: Brightfield (BF) and fluorescence merged images of encapsulated GUVs. Bottom: Confocal fluorescence images of intact synthetic cells expressing MscL in an uncompressed gel (+MscL −Compression) after 12 h. (b) Real-time degradation kinetics of fibrin gels embedded with GUVs started from t = 1hr monitored by optical density (OD_540_) for 12 h under three conditions: GUVs expressing MscL subjected to 1 minute compression (+MscL +Compression, green), GUVs expressing MscL without compression (+MscL −Compression, grey, control), and GUVs lacking MscL subjected to 1 minute compression (−MscL +Compression, red, control). Shaded bands represent standard deviation. n = 3-5. (c) (d) Characterization of mechanical properties of fibrin gels 12 h post-treatment (1 minute compression) via oscillatory shear rheology. (c) Storage modulus (*G’*) and (d) loss modulus (*G’’*) across conditions matching Figure 4b. A sharp decline in *G’* and *G’’* indicates fibrin gel liquefaction resulting from compression-induced synthetic cell rupture and tPA release. Shaded bands represent standard deviation. n = 3-7. Scale bar: 10 μm. Concentrations: tPA = 2 µg/mL. Plasminogen = 200 µg/mL. Cy5 = 2 µM.

Real-time turbidity tracking for 12 hours revealed obvious differences between conditions (**Fig. 4b, S4**). We noticed pronounced signal decline during the first hour across all conditions. Thus, we set the OD value at t = 1 hr as the background of the fibrin gel. Compressed gels containing synthetic cells (+MscL +Compression) exhibited progressive clearing between 6 and 10 hours. Furthermore, the gel was visibly liquefied after 12 hours. Uncompressed controls (+MscL −Compression) and compressed MscL-free controls (−MscL +Compression) showed no decrease in optical density over 12 hours. Confocal imaging of uncompressed controls at 12 hours confirmed intact GUVs in the gel (**Fig. 4a**), while most synthetic cells with MscL embedded in the compressed gel were found to have already ruptured. Luckily, we were also able to capture a synthetic cell rupturing in the compressed gel during imaging (**Fig. S5**). Quantification of overall fibrin gel degradation showed statistical significance between controls and synthetic cells with MscL embedded in compressed fibrin gel (**Fig. S6**).

Oscillatory shear rheology was performed 12 hours post-compression, confirming physical liquefaction of the gel (**Fig. 4c, 4d**). Uncompressed controls and MscL-free compressed controls maintained intact viscoelastic gel properties, with storage modulus *G’* ≈ 100 Pa and loss modulus *G’’* ≈ 3 Pa. In contrast, fibrin gels containing MscL-expressing GUVs subjected to compression underwent marked mechanical softening, with *G’* collapsing by three orders of magnitude and *G’’* dropping to < 0.1 Pa across tested angular frequencies. *G’* became too small and showed a negative number, which could not be plot in the figure. This drastic loss of viscoelasticity confirms force-triggered enzymatic liquefaction of the fibrin matrix.

## 4. Discussion

One of the major challenges in engineering mechano-responsive synthetic cells is matching the carrier’s mechanical activation threshold to physiologically relevant forces without compromising baseline stability. Previously, Hwang *et al*. demonstrated compression-triggered degradation of calcium-crosslinked alginate hydrogels by embedding phospholipid–block copolymer hybrid vesicles loaded with the calcium chelator EGTA [29]. Block copolymers substantially reinforce membrane toughness, raising the critical lysis tension to >20 mN/m. Because of this, the hybrid vesicles required high sustained compressive stresses of 33 to 55 kPa for 20 minutes to induce synthetic cell rupture and subsequent gel dissolution. In contrast, the mechano-enzymatic cascade developed here reduces the required compressive stress by more than an order of magnitude, liquefying fibrin gel in just 1 minute of 1.55 kPa compression.

In addition to our work, considerable effort has been devoted to embedding synthetic cells within gels to demonstrate spatial localization and compartmentalization [30,31], cell-cell communication [32,33], and stimuli sensing and cargo release [34–38]. To the best of our knowledge, most previous studies have used alginate and agarose hydrogels. None of them have demonstrated compression-induced gating of MscL in synthetic cells to trigger payload release within a physiologically relevant fibrin hydrogel—the primary structural network of pathological blood clots—nor have they shown autonomous, force-triggered dissolution of the enclosing fibrin gel.

To achieve autonomous clot-targeted fibrinolysis *in vivo*, future iterations of these synthetic cells can be further engineered with surface-displayed fibrin-binding receptors. Previous work has successfully coated GUV surfaces with fibronectin and collagen [39]. Incorporating functionalized phospholipids (such as biotin-conjugated lipids) or a SpyTag–SpyCatcher system fused to a transmembrane protein [40] into the GUV membrane can enable modular conjugation of fibrin-binding peptides (*e*.*g*., CREKA) [41] or fibrin-binding antibody fragments [42]. Fibrin-specific surface tethering offers two synergistic advantages: first, it promotes selective accumulation and retention of synthetic cells at thrombotic lesions under the shear flow of blood while minimizing systemic circulation and off-target hemorrhagic risks; second, physically anchoring the synthetic cell membrane to surrounding fibrin fibers establishes direct mechanical coupling between the extracellular matrix and the lipid bilayer. As activated platelets pull on tethered fibrin fibers during clot contraction, localized tension can be transmitted directly to the synthetic cell membrane, providing the force needed to open MscL and release tPA. This concept could be demonstrated by incorporating platelets into the fibrin gel, thereby showing that contractile forces originating from platelets can trigger MscL gating and tPA release.

## 5 Conclusion

In summary, we have engineered a mechano-responsive synthetic cell platform capable of transducing compressive stress into localized liquefaction of the fibrin gel. By integrating cell-free MscL expression, calcium-gated PLA_2_ membrane hydrolysis, and thrombolytic enzyme release, synthetic cells can respond to mechanical force and release payload for fibrinolysis. By applying a 1.55 kPa compressive load, we activate MscL channels, initiate vesicle rupture, and degrade fibrin gel, collapsing the storage modulus by three orders of magnitude. This mechanosensitive system provides a foundation for force-activated targeted drug delivery in thrombotic environments, serving as a versatile framework for force-gated therapeutic release in high-solid-stress tumor microenvironments, smart mechanosensitive hydrogels, and autonomous synthetic biological devices.

## CRediT authorship contribution statement

Cheng-Yen Lin: Writing – original draft, Visualization, Methodology, Investigation, Formal analysis, Data curation, Conceptualization, Writing code for building an analysis software tool. Sapun H. Parekh: Conceptualization, Funding acquisition, Readying and approving the manuscript. Allen P. Liu: Conceptualization, Supervision, Project administration, Funding acquisition, Readying and approving the manuscript.

## Acknowledgements

This research is supported by the American Heart Association Innovative Project Award (25 IPA1456706 to A.P.L. and S.H.P.) and the National Institutes of Health (R01 GM163198 to A.P.L.). The author also acknowledges the feedback and discussion from members of the Liu lab.

## References

[1] E.J. Benjamin, P. Muntner, A. Alonso, M.S. Bittencourt, C.W. Callaway, A.P. Carson, A.M. Chamberlain, A.R. Chang, S. Cheng, S.R. Das, F.N. Delling, L. Djousse, M.S.V. Elkind, J.F. Ferguson, M. Fornage, L.C. Jordan, S.S. Khan, B.M. Kissela, K.L. Knutson, T.W. Kwan, D.T. Lackland, T.T. Lewis, J.H. Lichtman, C.T. Longenecker, M.S. Loop, P.L. Lutsey, S.S. Martin, K. Matsushita, A.E. Moran, M.E. Mussolino, M. O’Flaherty, A. Pandey, A.M. Perak, W.D. Rosamond, G.A. Roth, U.K.A. Sampson, G.M. Satou, E.B. Schroeder, S.H. Shah, N.L. Spartano, A. Stokes, D.L. Tirschwell, C.W. Tsao, M.P. Turakhia, L.B. VanWagner, J.T. Wilkins, S.S. Wong, S.S. Virani, Heart Disease and Stroke Statistics-2019 Update: A Report From the American Heart Association, Circulation 139 (2019) e56–e528.

[2] N. Mackman, W. Bergmeier, G.A. Stouffer, J.I. Weitz, Therapeutic strategies for thrombosis: new targets and approaches, Nature Reviews Drug Discovery 2020 19:5 19 (2020) 333–352.

[3] W. Zhang, Y. Pan, J. Ding, D. Xu, W. Wang, Thrombolytic therapy efficacy in cardiopulmonary resuscitation: Investigating the effect of recombinant tissue plasminogen activator (Review), Mol. Med. Rep. 32 (2025) 1–14.

[4] S. Yaghi, J.Z. Willey, B. Cucchiara, J.N. Goldstein, N.R. Gonzales, P. Khatri, L.J. Kim, S.A. Mayer, K.N. Sheth, L.H. Schwamm, Treatment and outcome of hemorrhagic transformation after intravenous alteplase in acute ischemic stroke a scientific statement for healthcare professionals from the American Heart Association/American Stroke Association, Stroke 48 (2017) e343–e361.

[5] W.A. Lam, O. Chaudhuri, A. Crow, K.D. Webster, T. De Li, A. Kita, J. Huang, D.A. Fletcher, Mechanics and contraction dynamics of single platelets and implications for clot stiffening, Nat. Mater. 10 (2010) 61.

[6] R.I. Litvinov, J.W. Weisel, Blood clot contraction: Mechanisms, pathophysiology, and disease, Res. Pract. Thromb. Haemost. 7 (2022) 100023.

[7] D.B. Cines, T. Lebedeva, C. Nagaswami, V. Hayes, W. Massefski, R.I. Litvinov, L. Rauova, T.J. Lowery, J.W. Weisel, Clot contraction: compression of erythrocytes into tightly packed polyhedra and redistribution of platelets and fibrin, Blood 123 (2014) 1596–1603.

[8] P. Jolugbo, R.A.S. Ariëns, Thrombus Composition and Efficacy of Thrombolysis and Thrombectomy in Acute Ischemic Stroke, Stroke 52 (2021) 1131–1142.

[9] S. Kumar, Y. Wang, M. Hedayati, F. Fleissner, M.K. Rausch, S.H. Parekh, Structural control of fibrin bioactivity by mechanical deformation, Proc. Natl. Acad. Sci. U. S. A. 119 (2022) e2117675119.

[10] M.N. Holme, I.A. Fedotenko, D. Abegg, J. Althaus, L. Babel, F. Favarger, R. Reiter, R. Tanasescu, P.L. Zaffalon, A. Ziegler, B. Müller, T. Saxer, A. Zumbuehl, Shear-stress sensitive lenticular vesicles for targeted drug delivery, Nature Nanotechnology 2012 7:8 7 (2012) 536–543.

[11] N. Korin, M. Kanapathipillai, B.D. Matthews, M. Crescente, A. Brill, T. Mammoto, K. Ghosh, S. Jurek, S.A. Bencherif, D. Bhatta, A.U. Coskun, C.L. Feldman, D.D. Wagner, D.E. Ingber, Shear-activated nanotherapeutics for drug targeting to obstructed blood vessels, Science (1979). 337 (2012) 738–742.

[12] C. Xu, S. Hu, X. Chen, Artificial cells: from basic science to applications, Mater. Today (Kidlington) 19 (2016) 516.

[13] J.W. Hindley, D.G. Zheleva, Y. Elani, K. Charalambous, L.M.C. Barter, P.J. Booth, C.L. Bevan, R. V. Law, O. Ces, Building a synthetic mechanosensitive signaling pathway in compartmentalized artificial cells, Proc. Natl. Acad. Sci. U. S. A. 116 (2019) 16711–16716.

[14] H. Moghimianavval, K.J. Loi, S.W. Hwang, Y. Bashirzadeh, A.P. Liu, Light-Based Juxtacrine Signaling Between Synthetic Cells, Small Science 5 (2025) 2400401.

[15] Z.A. Manzer, S. Ghosh, M.L. Jacobs, S. Krishnan, W.R. Zipfel, M. Pineros, N.P. Kamat, S. Daniel, Cell-Free Synthesis of a Transmembrane Mechanosensitive Channel Protein into a Hybrid-Supported Lipid Bilayer, ACS Appl. Bio Mater. 4 (2021) 3101–3112.

[16] J. Garamella, S. Majumder, A.P. Liu, V. Noireaux, An Adaptive Synthetic Cell Based on Mechanosensing, Biosensing, and Inducible Gene Circuits, ACS Synth. Biol. 8 (2019) 1913–1920.

[17] Y.Y. Hsu, S.W. Hwang, S.J. Chen, E. Alsberg, A.P. Liu, Development of mechanosensitive synthetic cells for biomedical applications, SLAS Technol. 29 (2024) 100095.

[18] S. Majumder, A.P. Liu, Bottom-up synthetic biology: modular design for making artificial platelets, Phys. Biol. 15 (2017).

[19] S.I. Sukharev, P. Blount, B. Martinac, F.R. Blattner, C. Kung, A large-conductance mechanosensitive channel in E. coli encoded by mscL alone, Nature 1994 368:6468 368 (1994) 265–268.

[20] E. Perozo, D.M. Cortes, P. Sompornpisut, A. Kloda, B. Martinac, Open channel structure of MscL and the gating mechanism of mechanosensitive channels, Nature 2002 418:6901 418 (2002) 942–948.

[21] S. Majumder, J. Garamella, Y.L. Wang, M. Denies, V. Noireaux, A.P. Liu, Cell-sized mechanosensitive and biosensing compartment programmed with DNA, Chemical Communications 53 (2017) 7349–7352.

[22] T. Chakraborty, S. V. Wegner, Cell to Cell Signaling through Light in Artificial Cell Communities: Glowing Predator Lures Prey, ACS Nano 15 (2021) 9434–9444.

[23] J.E. Burke, E.A. Dennis, Phospholipase A2 structure/function, mechanism, and signaling, J. Lipid Res. 50 (2009) S237–S242.

[24] M. Tschirhart, M. Martin, A. Curtiaud, E. Angles-Cano, F. Meziani, F. Toti, J. Helms, Physiopathology of fibrinolysis in sepsis-induced disseminated intravascular coagulation: Emerging mechanisms and pharmacological targets, Ann. Intensive Care 16 (2026) 100008.

[25] G. Chiou, S. Stagg, G. Gonzales, L. Danford, I. Arredondo, R. Bizios, J.L. Ong, T. Guda, Matrix influence of collagen: fibrin interpenetrating hydrogels on microvascular networks and osteogenesis, Biomaterials Advances 179 (2026) 214518.

[26] R.I. Litvinov, J.W. Weisel, Fibrin mechanical properties and their structural origins, Matrix Biology 60–61 (2017) 110–123.

[27] K.J. Loi, H. Moghimianavval, A.P. Liu, Reconstitution of the Bacterial Glutamate Receptor Channel by Encapsulation of a Cell-Free Expression System, J. Vis. Exp. 2024 (2024) 10.3791/66595.

[28] Y.Y. Hsu, A.M. Resto Irizarry, J. Fu, A.P. Liu, Mechanosensitive channel-based optical membrane tension reporter, ACS Sens. 8 (2023) 12.

[29] S.W. Hwang, C.M. Lim, C.T. Huynh, H. Moghimianavval, N.A. Kotov, E. Alsberg, A.P. Liu, Hybrid Vesicles Enable Mechano-Responsive Hydrogel Degradation, Angew. Chem. Int. Ed. 62 (2023) e202308509.

[30] L. Aufinger, F.C. Simmel, Artificial Gel-Based Organelles for Spatial Organization of Cell-Free Gene Expression Reactions, Angew. Chem. Int. Ed. 57 (2018) 17245–17248.

[31] M.E. Allen, J.W. Hindley, N. O’Toole, H.S. Cooke, C. Contini, R. V. Law, O. Ces, Y. Elani, Biomimetic behaviors in hydrogel artificial cells through embedded organelles, Proc. Natl. Acad. Sci. U. S. A. 120 (2023) e2307772120.

[32] H. Niederholtmeyer, C. Chaggan, N.K. Devaraj, Communication and quorum sensing in non-living mimics of eukaryotic cells, Nature Communications 2018 9:1 9 (2018) 5027–.

[33] J.M. Smith, D. Hartmann, M.J. Booth, Engineering cellular communication between light-activated synthetic cells and bacteria, Nature Chemical Biology 2023 19:9 19 (2023) 1138–1146.

[34] T. Vermonden, R. Censi, W.E. Hennink, Hydrogels for Protein Delivery, Chem. Rev. 112 (2012) 2853–2888.

[35] S.G. Lévesque, M.S. Shoichet, Synthesis of Enzyme-Degradable, Peptide-Cross-Linked Dextran Hydrogels, Bioconjug. Chem. 18 (2007) 874–885.

[36] J. Hu, G. Zhang, S. Liu, Enzyme-responsive polymeric assemblies, nanoparticles and hydrogels, Chem. Soc. Rev. 41 (2012) 5933–5949.

[37] S.W. Hwang, Y. Li, A.A. Green, A.P. Liu, pH-Responsive Synthetic Cells for Programmable In Situ Protein Synthesis and Release, Advanced Materials (2026) e75654.

[38] O. Thaden, N. Schneider, T. Walther, E. Spiller, A. Taoum, K. Gopfrich, D. Duarte Campos, Bioprinting of Synthetic Cell-like Lipid Vesicles to Augment the Functionality of Tissues after Manufacturing, ACS Synth. Biol. 13 (2024) 2436–2446.

[39] K.Y. Lee, H.T. Nguyen, S. Jeong, K.K. Parker, K. Shin, Extracellular Matrix-Coated Vesicles as a Biomimetic Model of MembraneMatrix Interplay, Small Methods 10 (2026).

[40] H. Moghimianavval, C. Patel, S. Mohapatra, S.W. Hwang, T. Kayikcioglu, Y. Bashirzadeh, A.P. Liu, T. Ha, Engineering Functional Membrane–Membrane Interfaces by InterSpy, Small 19 (2023) 2202104.

[41] D. Simberg, T. Duza, J.H. Park, M. Essler, J. Pilch, L. Zhang, A.M. Derfus, M. Yang, R.M. Hoffman, S. Bhatia, M.J. Sailor, E. Ruoslahti, Biomimetic amplification of nanoparticle homing to tumors, Proc. Natl. Acad. Sci. U. S. A. 104 (2007) 932–936.

[42] K. Nellenbach, E. Mihalko, S. Nandi, D.W. Koch, J. Shetty, L. Moretti, J. Sollinger, N. Moiseiwitsch, A. Sheridan, S. Pandit, M. Hoffman, L. V. Schnabel, L. Andrew Lyon, T.H. Barker, A.C. Brown, Ultrasoft platelet-like particles stop bleeding in rodent and porcine models of trauma, Sci. Transl. Med. 16 (2024).

