## Supplementary Information for "Force-Responsive Synthetic Cells for Localized Fibrinolysis"

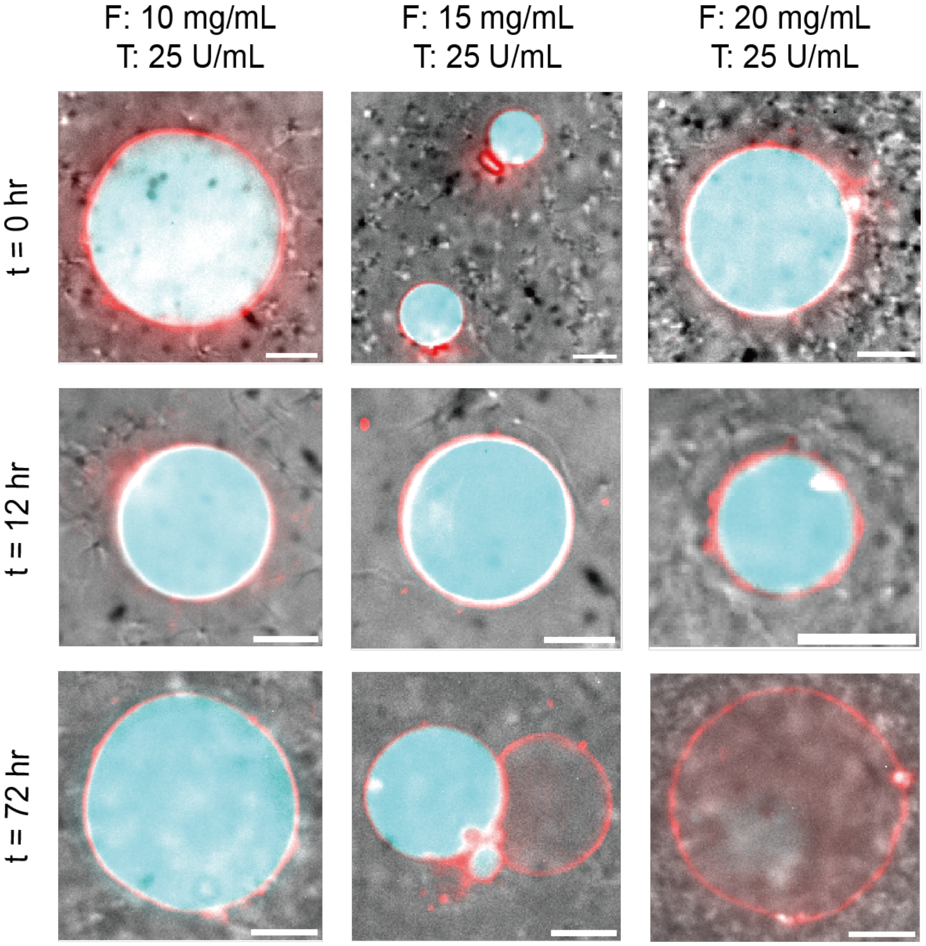


**Fig. S1. Long-term GUV stability with different concentrations of fibrinogen in a fibrin gel.** Long-term stability of GUVs encapsulating Cy5 dye embedded in fibrin gels at 10, 15, and 20 mg/mL was observed over 72 hr. Scale bar: 10 μm. Concentrations: Fibrinogen (F) = 5 mg/mL. Thrombin (T) = 5 U/mL. Cy5 = 2 μM.

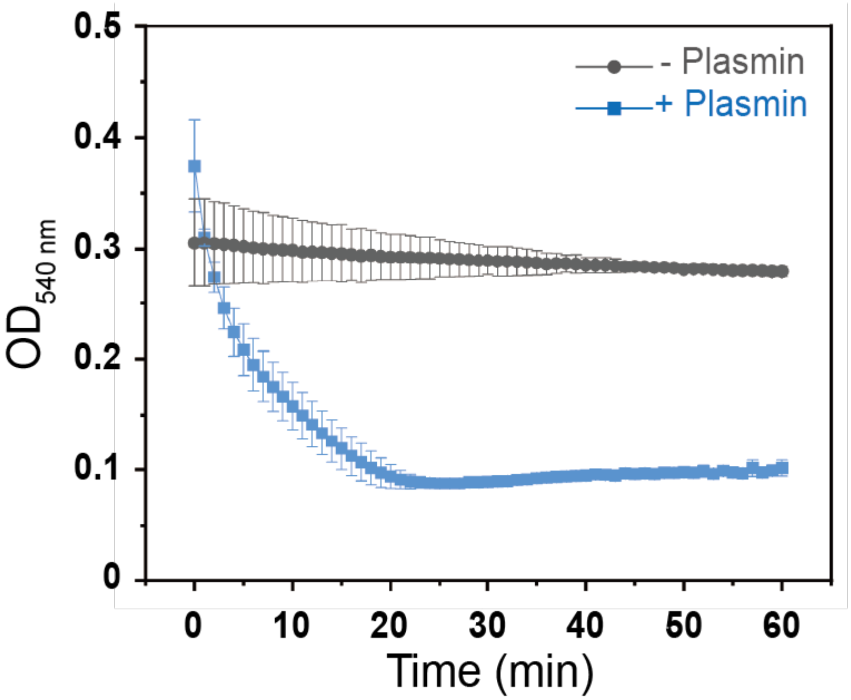


**Fig. S2. Enzymatic degradation of fibrin.** Fibrin gel degradation kinetics monitored via $OD_{540}$ over 60 min in the presence (blue) or absence (red) of plasmin. Error bars represent standard deviation. n = 3 and 4. Concentration: Plasmin = 400 ng/µL.

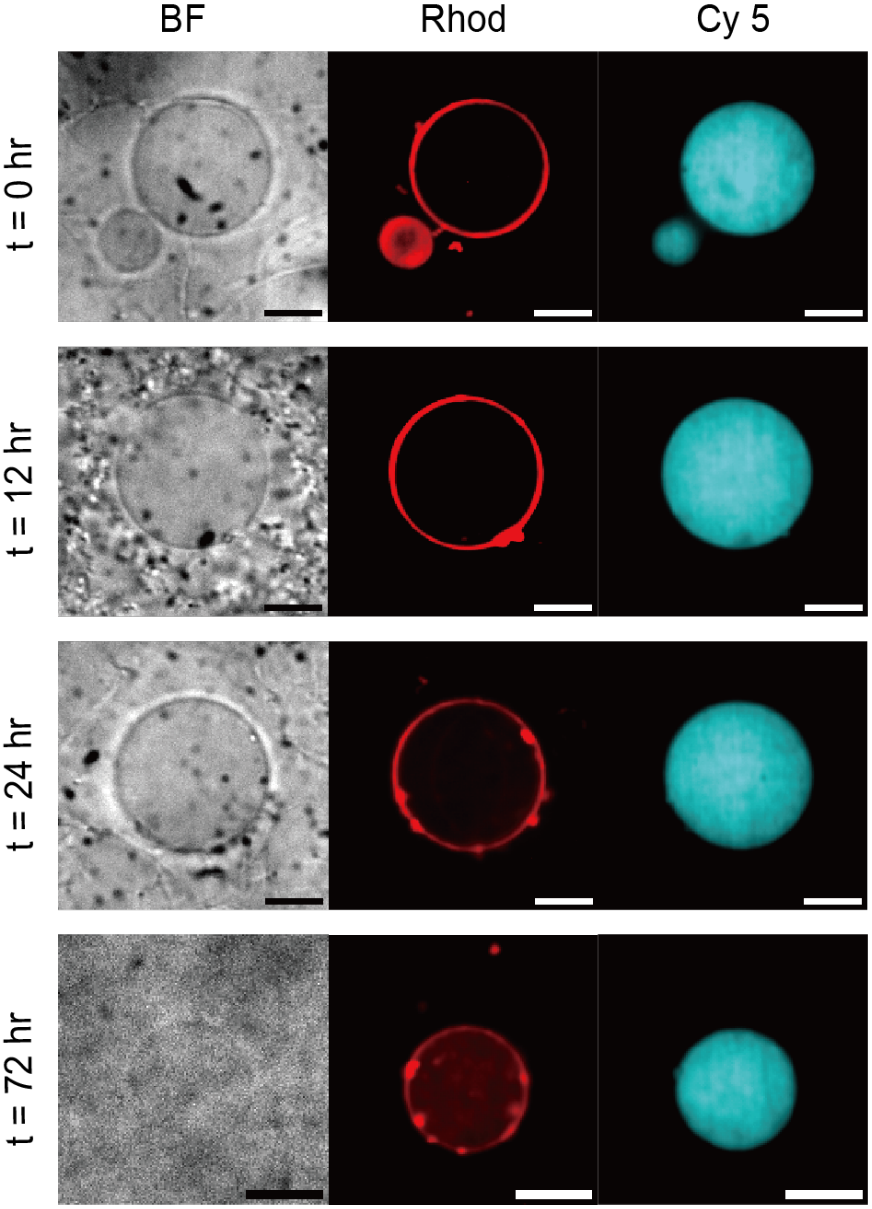


**Fig. S3. Long-term GUV stability in a fibrin gel.** Long-term stability of GUVs encapsulating Cy5 dye embedded in 5 mg/mL fibrin gel was observed over 72 hr. Scale bar: 10 μm. Concentrations: Fibrinogen = 5 mg/mL. Thrombin = 5 U/mL. Cy5 = 2 μM.

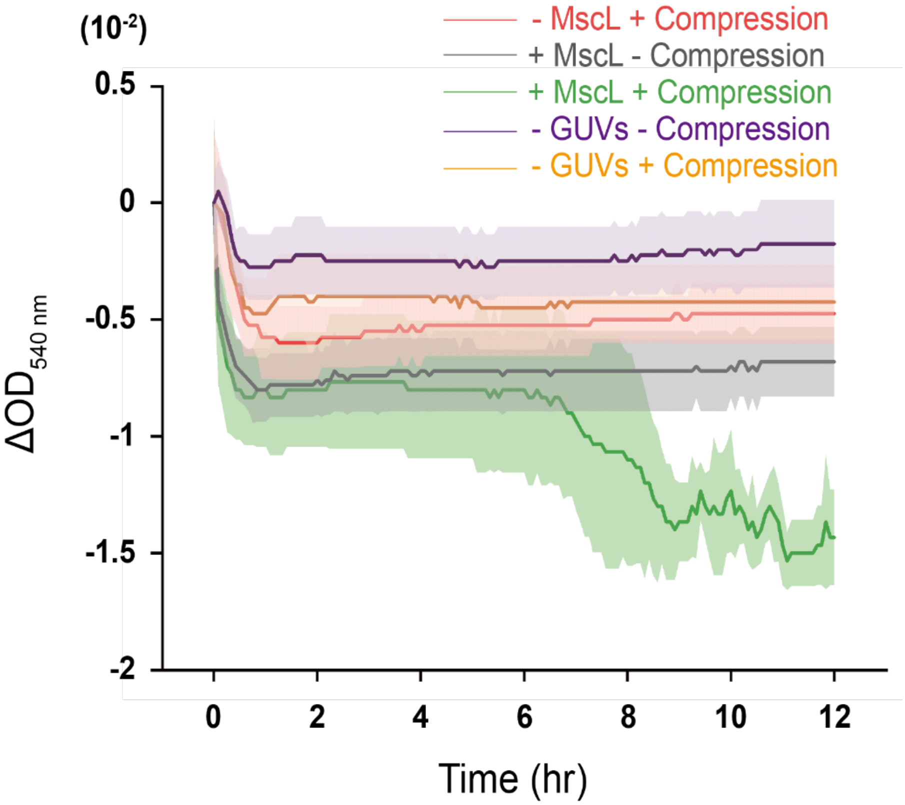


**Fig. S4. Degradation kinetics of fibrin gels.** Real-time degradation kinetics of fibrin gels embedded started from t = 0 monitored by optical density ($OD_{540}$) for 12 h under five conditions: GUVs expressing MscL subjected to 1 minute compression (+MscL +Compression, green), GUVs expressing MscL without compression (+MscL −Compression, grey, control), GUVs lacking MscL subjected to 1 minute compression (−MscL +Compression, red, control), no GUVs embedded subjected to 1 minute compression (-GUVs +Compression, orange, control) and no GUVs embedded without compression (-GUVs -Compression, purple, control). Shaded bands represent standard deviation. n = 3-5.

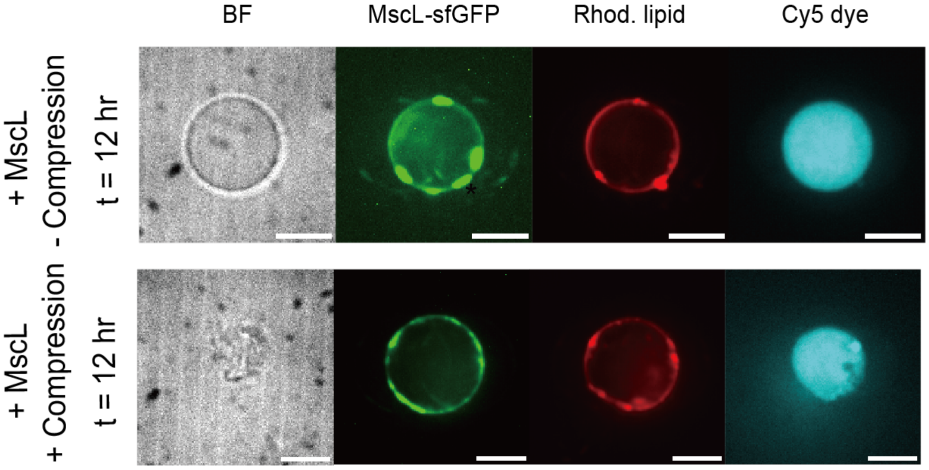


**Fig. S5. Rupture of mechanically triggered synthetic cells in fibrin gel with compression.** Confocal fluorescence images of intact synthetic cells expressing MscL in an uncompressed gel (+MscL −Compression) and rupturing synthetic cells expressing MscL in a compressed gel (+MscL +Compression) after 12 h. The images were captured sequentially, and the Cy5 and BF images showed active rupture of the synthetic cell. Scale bar: 10 μm.

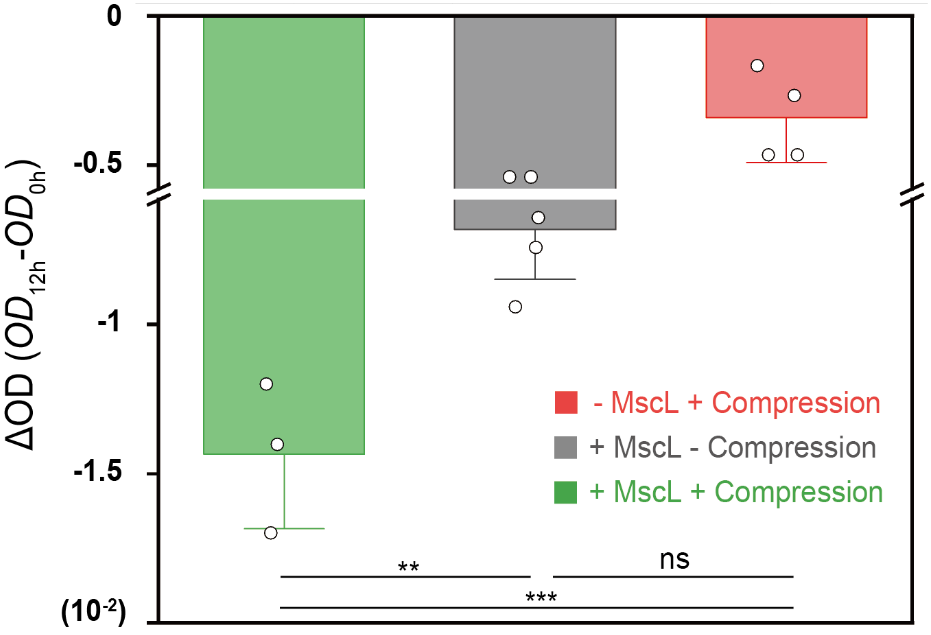


**Fig. S6. Quantification of overall fibrin gel degradation.** Overall fibrin gel degradation expressed as the net change in turbidity ($\Delta OD_{540} = OD_{12h} – OD_{0h}$) extracted from Figure S4. Statistical significance was determined by ANOVA (ns = not significant, ** $p < 0.01$, *** $p < 0.001$). n = 3-5 independent experiments.

**Table S1. DNA sequences of the DNA components used in this study.**

| | |
|---|---|
| MscL-sfGFP | GAAATTAATACGACTCACTATAGGGAGACCACAACGGTTTCCCTCTAGAAA<br>TAATTTTGTTTAACTTTAAGAAGGAGATATACCAATGAGCATTATTAAAGAATT<br>TCGCGAATTTGCGATGCGCGGGAACGTGGTGGATTTGGCGGTGGGTGTC<br>ATTATCGGTGCGGCATTCGGGAAGATTGTCTCTTCACTGGTTGCCGATATC<br>ATCATGCCTCCTCTGGGCTTATTAATTGGCGGGATCGATTTTAAACAGTTTG<br>CTGTCACGCTACGCGATGCGCAGGGGGATATCCCTGCTGTTGTGATGCAT<br>TACGGTGTCTTCATTCAAAACGTCTTTGATTTTCTGATTGTGGCCTTTGCCA<br>TCTTTATGGCGATTAAGCTAATCAACAAACTGAATCGGAAAAAAGAAGAAC<br>CAGCAGCCGCACCTGCACCAACTAAAGAAGAAGTATTACTGACAGAAATTC<br>GTGATTTGCTGAAAGAGCAGAATAACCGCTCTGGAAGCGGAGGATCCGG<br>GATGCGTAAAGGCGAAGAGCTGTTCACTGGTGTCGTCCCTATTCTGGTGG<br>AACTGGATGGTGATGTCAACGGTCATAAGTTTTCCGTGCGTGGCGAGGGT<br>GAAGGTGACGCAACTAATGGTAAACTGACGCTGAAGTTCATCTGTACTACT<br>GGTAAACTGCCGGTACCTTGGCCGACTCTGGTAACGACGCTGACTTATGG<br>TGTTCAGTGCTTTGCTCGTTATCCGGACCATATGAAGCAGCATGACTTCTT<br>CAAGTCCGCCATGCCGGAAGGCTATGTGCAGGAACGCACGATTTCCTTTA<br>AGGATGACGGCACGTACAAAACGCGTGCGGAAGTGAAATTTGAAGGCGAT<br>ACCCTGGTAAACCGCATTGAGCTGAAAGGCATTGACTTTAAAGAAGACGG<br>CAATATCCTGGGCCATAAGCTGGAATACAATTTTAACAGCCACAATGTTTAC<br>ATCACCGCCGATAAACAAAAAAATGGCATTAAAGCGAATTTTAAAATTCGCC<br>ACAACGTGGAGGATGGCAGCGTGCAGCTGGCTGATCACTACCAGCAAAA<br>CACTCCAATCGGTGATGGTCCTGTTCTGCTGCCAGACAATCACTATCTGAG<br>CACGCAAAGCGTTCTGTCTAAAGATCCGAACGAGAAACGCGATCATATGG<br>TTCTGCTGGAGTTCGTAACCGCAGCGGGCATCACGCATGGTATGGATGAA<br>CTATACAAATAATGAATAACTAATCC |
